# Nerve Injury Increases AAV9-Delivered GCaMP6s Protein Levels in Sensory Neurons

**DOI:** 10.64898/2026.12.03.771128

**Authors:** Alina-Cristina Marin, Feng Wang, Yue Wang, Qin Zheng, Marie-Eve Paquet, Yves De Koninck, Franziska Denk, George L Goodwin

**Affiliations:** Wolfson Sensory, Pain and Regeneration Centre (SPaRC), King’s College London, London, SE1 1UL, United Kingdom; CERVO Brain Research Centre, Québec Mental Health Institute, Quebec City, QC, G1E 0N5, Canada; Department of Anesthesiology and Critical Care Medicine, Johns Hopkins University, School of Medicine, Baltimore, MD, USA; Department of Anesthesiology and Intensive Care, Faculty of Medicine, Université Laval, QC, G1V 0A6, Canada

**Author notes:** Corresponding author: Dr George Goodwin, Wolfson Sensory, Pain and Regeneration Centre (SPaRC), King’s College London, London SE1 1U.

## Abstract

Functional optical imaging has become a method of choice to measure population activity in vivo. An increasing number of studies are using this approach to investigate plastic changes in sensory processing. Yet, because calcium indicators are used as indirect proxies of activity, it becomes important to assess the linearity of their reporting behaviour when cellular activity is changed or in models of pathology. Here we investigated the response properties of L4 dorsal root ganglion (DRG) neurons after nerve injury using *in vivo* imaging of virally transduced GCaMP6s. Unexpectedly, we found markedly increased baseline GCaMP6s fluorescence in DRG cell bodies in the nerve injured animals. Yet, exciting GCaMP at the calcium-insensitive isosbestic point revealed a similar increase in fluorescence in nerve-injured DRGs, indicating that the higher fluorescence was not reflecting higher baseline calcium levels. Similarly, using the ratiometric calcium indicator Twitch-2B revealed no difference in baseline calcium. Immunoblotting for GCaMP6s revealed increased protein expression in transduced DRGs following nerve injury. In contrast, baseline GCaMP6s fluorescence was not affected by nerve injury in transgenic GCaMP6s mice. Thus, nerve injury appears to enhance AAV-mediated GCaMP6s protein expression. This finding needs to be taken in consideration when studying effects of transduction of sensors to assess changes in activity in experimental models of pathology as several factors may affect the behaviour and expression of the sensor.

**Summary:** Nerve injury induces an increase in AAV9-expressed GCaMP6s protein in sensory neurons.

## 1. Introduction

Genetically encoded calcium indicators (GECIs), such as GCaMPs, are widely used for in vivo imaging of neuronal activity. These indicators can be expressed in neurons through viral delivery or using transgenic mouse lines^1–3^. In this study, we aimed to use AAV9-delivered GCaMP6s to assess sensory neuron function following peripheral nerve injury. However, unexpectedly, neurons from nerve injured mice had increased basal GCaMP6s fluorescence (F_0_) compared to uninjured controls. This led us to investigate whether the cause of fluorescence elevation is of biological significance or a technical artefact related to GCaMP6s expression.

GCaMPs were developed to sense changes to intracellular calcium levels^4^. These indicators are comprised of circularly permutated GFP, calmodulin and M13 peptide. When intracellular calcium rises, calcium ions bind to calmodulin, triggering a conformation change that increases fluorescence^5^. Thus, these indicators are able to measure action potential induced calcium fluctuations, as a proxy for neuronal activity. However, GCaMP can also be altered in a calcium independent manner. The protein itself, especially if virally delivered, will vary in expression level from cell to cell^6^, and because the sensor is non-ratiometric, fluorescence cannot be used to measure calcium levels. Like many other fluorescent proteins derived from GFP, GCaMP indicators are also sensitive to changes in hydrogen ion [H^+^] concentration with decreases in pH quenching fluorescence^5,7^. GCaMP fluorescence is therefore influenced by intracellular calcium, intracellular [H^+^] concentration and GCaMP protein levels.

Peripheral nerve injury induces a wide range of molecular and physiological changes in sensory neurons, some of which might modify basal GCaMP fluorescence. For example, nerve injury induces transcriptional changes in sensory neurons, including increased expression of ion channels and regeneration associated genes^8–10^. However, it is not known whether nerve injury can affect transgene expression in sensory neurons. Neuronal excitability is altered following nerve injury: electrophysiological studies show that injured neurons exhibit lower rheobase, subthreshold membrane oscillations and increased spontaneous activity compared to uninjured neurons^11–14^. There are also changes to calcium homeostasis following nerve injury, including alterations to voltage-gated calcium currents, decreased endoplasmic reticulum calcium stores and changes to calcium transient kinetics^15–17^. Intracellular pH has not been assessed in sensory neurons following nerve injury. Nerve injury increases extracellular [H⁺] concentrations at the injury site^18^, but its effects on somatic intracellular [H⁺] remain unknown.

In this study, we set out to determine how nerve injury increases baseline GCaMP fluorescence in sensory neurons. Specifically, our objective was to determine if changes are mediated by: 1) increased intracellular calcium, 2) increased [H^+^] concentration, or 3) increased GCaMP6s protein levels*. In vivo* imaging of the L4 DRG was performed in mice with AAV-mediated GCaMP6s expression following crush injury, chronic constriction injury (CCI), and spared nerve injury (SNI). We then focused on the crush and SNI models to investigate what causes the changes to GCaMP6s fluorescence. Finally, basal GCaMP6s fluorescence was measured following SNI in transgenic GCaMP6s mice to see whether the observed changes are specific to virally-mediated delivery of GCaMP6s.

## 2. Materials and Methods

### Animals

Animal experiments conducted in the UK: Adult C57BL/6J male and female mice (n = 32, 12-43 weeks of age; Charles River, UK) were used in this study. Mice were housed on a 12/12 h light/dark cycle with a maximum of 5 mice per cage, with food and water available *ad libitum*. All experiments were performed in accordance with the United Kingdom Home Office Animals (Scientific Procedures) Act (1986). Reporting of animal experiments complies with the ARRIVE guidelines 2.0. Animals undergoing behavioural experiments were randomly assigned to treatment groups. Blinding during in vivo imaging and behaviour was not possible for nerve injury models due to the obvious phenotype in these mice i.e. altered gait and dragging of the affected hind limb.

All animal experiments in Canada were conducted in accordance with the guidelines of the Canadian Council on Animal Care (CCAC) and were approved by the Laval University Animal Protection Committee (CPAUL). A total of 13 adult male and female SNS-Cre mice^19^ were used in 2-photon recording experiments.

Animal experiments conducted in the USA: All animal procedures were approved by the Johns Hopkins University Animal Care and Use Committee and complied with NIH guidelines. Pirt-Cre;GCaMP6s mice were generated by crossing Pirt-Cre and Rosa26-LSL-GCaMP6s lines, and all mice were heterozygous. A total of 17 mice of both sexes were used.

### Administration of fluorescent indicators

Fluorescent proteins were delivered to sensory neurons via a viral strategy using two different methods: either delivery to mouse pups or intrathecal injections in adult mice. Full details of the viruses used in this study are provided in supplementary table 1.

#### Viral vector delivery to mouse pups

GCaMP6s^4^ and Topaz Q69M Cerulean were delivered to sensory neurons via an adeno-associated viral vector of serotype 2/9 (AAV2/9), which was administered to mouse pups at P2-P6 as previously described^2^. Briefly, pups were temporarily separated from their mother in groups of three or four. 6µl of AAV2/9 virus was then injected subcutaneously in the nape of the neck, and pups were returned to their nest. Alternatively, intraplantar injections were performed in pups using a 10 µL Hamilton syringe with a 34G needle of either Topaz Q69M Cerulean or AAV9.CAG.Flex.GCaMP6s (Addgene, 100842). *In vivo* imaging was performed in adulthood (12-43 weeks of age).

#### Intrathecal administration of viral vectors

AAV2/PHP.eb-CAG-Twitch 2B was delivered into the intrathecal space of adult mice as previously described^1,20^. Briefly, after pre-operative subcutaneous administration of 0.1mg/kg buprenorphine (Henry Schein, Melville, NY), mice were anaesthetised with isoflurane (Vetpharma, Leeds, UK), using 4% for induction and 2% for maintenance in 1-1.5 L/min O2. After shaving the fur from the back and disinfecting the skin with iodine, an incision was made over the T12-T13 vertebral region to expose the intervertebral membrane. The membrane and dura between the vertebrae were cut to allow insertion of a 0.2mm diameter catheter (Braintree Scientific, USA) of 10mm length in the caudal direction. Virus was infused at a rate of 1.2ul/min, and the tubing was left for 2 mins before removal. Dura gel (Cambridge NeuroCare) was placed onto the dura to prevent leakage of cerebrospinal fluid. The incision site was closed using two metal clips (Reflex, 7 mm, Fine Science Tools), and the animal was allowed to recover in a heated chamber before being returned to its home cage.

Details of the viral constructs used in this study can be found in supplementary table 1.

### Nerve injury models

Mice were randomly assigned to nerve injury or sham control groups using block randomisation to ensure balanced allocation with respect to sex and cage. Mice were at least 10 weeks of age when the injury was induced.

#### Nerve crush

After pre-operative subcutaneous administration of 0.1 mg/kg buprenorphine, GCaMP6s, Topaz Q69M Cerulean and Twitch-2B mice were anaesthetised with isoflurane using 4% for induction and 2% for maintenance in 1-1.5 L/min O2. The fur overlying the left thigh was shaved and disinfected with iodine solution (Betadine). An incision was made in the skin over the left thigh of the mouse, and the underlying muscle was blunt dissected to expose the sciatic nerve as it emerges from the sciatic foramen. The nerve was freed from surrounding connective tissue and subjected to a bilateral crush just proximal to the trifurcation using forceps (Dumont #5, Fine Science tools, Foster City, CA, USA). The wound was closed with a 7mm metal clip which was removed 7–10 days after the procedure. Sham surgery was performed identically, except the nerve was only exposed by blunt dissection without being mechanically disturbed. The mouse was kept on a heating pad throughout the procedure and allowed to recover in a heated cage for 5 minutes before being returned to the home cage, where all mice were observed until normal behaviour was restored. Post-operative care included weighing, daily checks of the incision site and administration of 5-10mg/kg per day Meloxicam (Metacam oral suspension, Boehringer Ingelheim) in food (Nutra-Gel AIN-93 Complete Nutrition, Bio-Serv) for 3 days post-surgery.

#### Spared nerve injury

Using the same pre-operative procedures and anaesthetic regimen as for nerve crush surgery, a small incision was made in the lateral thigh of AAV9-GCaMP6s mice to expose the sural, common peroneal and tibial nerves. The common peroneal and tibial nerves were freed from surrounding connective tissue, tightly ligated using sterile 6-0 silk thread and transected 1-2mm distal to the ligation. The muscle layers were reapproximated, and skin incision was closed with metal clips. Sham surgery was performed identically, except the nerves were only exposed by blunt dissection.

Transgenic GCaMP6s underwent SNI surgery as described previously^21^.

#### Sciatic nerve cuff

This surgery was performed as previously described^22^. Briefly, in adult SNS Cre mice that had previously been administered AAV9.CAG.Flex.GCaMP6s, injury was induced by placing a polyethylene cuff (2 mm in length, inner diameter 0.38 mm, Intramedic PE-20, Fisher, 1417011A) around the sciatic nerve of adult mice.

### *In vivo* imaging of fluorescent indicators in the L4 DRG using 1- and 2-photon imaging

#### 1-photon imaging at King’s College London

*In vivo* imaging was performed as previously described^2^. Briefly, mice were anesthetized using a combination of drugs: 1-1.25 g/kg 12.5% w/v urethane (Sigma, UK) administered intraperitoneally and 0.5-1.5 % isoflurane delivered via a nose cone. Body temperature was monitored using a rectal probe and maintained close to 37°C using a heating pad. An incision was made in the skin on the back, and the muscle overlying the L3-L5 DRG was removed. Using fine-tipped rongeurs, the bone surrounding the L4 DRG was carefully removed. The exposure was then stabilized at the neighbouring vertebrae using spinal clamps (Precision Systems and Instrumentation, VA, USA) attached to a custom-made stage. Finally, the DRG was covered with silicone elastomer (World Precision Instruments, Ltd) to maintain a physiological environment. Prior to imaging, we administered a subcutaneous injection of 0.25 ml 0.9 % sterile saline to keep the mouse hydrated. It was then placed onto the stage of a confocal microscope.

For imaging experiments conducted on AAV9-delivered GCaMP6s mice, an Eclipse Ni-E FN upright confocal/multiphoton microscope (Nikon) was used. A 488-nm Argon ion laser line was used to excite GCaMP6s, and the signal was collected at 500–550 nm. All images were acquired using a 10× dry objective. For GCaMP6s experiments, time lapse recordings were taken with an in-plane resolution of 512 × 512 pixels and a partially (66%) open pinhole for confocal image acquisition. All recordings were acquired at 3.65 Hz. In some experiments, a 1024×1024 resolution Z-stack was taken at the end of the experiment using a 488-nm laser to excite GCaMP6s in its calcium dependent state or a 405-nm laser to excite GCaMP6s close to its isosbestic point, at which the signal is very slightly negatively correlated with calcium ion concentration^5^. Signal was collected at 500-550nm for both excitation lines. Stacks were taken every 4 µm over a typical z-range of 80µm with the pinhole closed.

For the ratiometric Fluorescence Resonance Energy Transfer (FRET) based fluorescent constructs – Twitch-2B and Topaz Q69M Cerulean – an AXR Multiphoton/confocal microscope was used in confocal mode. All images were acquired using a 10× dry objective. A 445nm laser line was used to excite the FRET CFP donor. Emission was collected at 492-515nm and 525-555nm for CFP and YFP variants, respectively. In some experiments, timelapse recordings were taken at 4 Hz using the same settings described for GCaMP6s. Stacks were taken every 6 µm over a typical z-range of 80µm with the pinhole closed. Laser power and gain were kept the same for all animals within an individual cohort.

#### 1-photon recordings at John Hopkins

The entire L4 DRG of transgenic GCaMP6s mice was imaged *in vivo* using a previously described approach^21^. Mice were positioned prone on a custom-built microscope stage, and the spinal column was stabilized with clamps at two locations. Anaesthesia was maintained by administering 1.5–2% isoflurane in oxygen through a nose cone. Body temperature was monitored with a rectal probe and maintained at 37 ± 0.5°C using a heating pad. Images were collected using a Leica LSI laser-scanning confocal microscope fitted with a 5× macro dry objective (NA 0.5) and a fast EM-CCD camera. With the DRG positioned in the focal plane, recordings were acquired in frame-scan mode at a rate of 10 frames every 6–7 s, at depths ranging from 0 to 70 μm beneath the dura. Quiescent calcium activity was recorded for approximately 105 s in the absence of peripheral stimulation. Laser power and gain were kept the same for all animals within an individual cohort.

#### 2-photon imaging at Université Laval

Imaging was carried out as previously described^23,24^. Briefly, SNS Cre adult mice (after AAV9.CAG.Flex.GCaMP6s viral injection) that underwent cuff-injury or sham surgery were deeply anesthetized intraperitoneally with 100 mg/kg ketamine, 15 mg/kg xylazine, and 2.5 mg/kg acepromazine (A7111, Sigma-Aldrich)^23,24^. Laminectomy was performed to expose L4 DRG, and the spinal columns flanking the laminectomy exposure were clamped with two clamps of a home-made spinal stabilization device to fix the animals. 3% agar solution was used to make a pool for holding Ringer solution (in mM: 126 NaCl, 2.5 KCl, 2 CaCl2, 2 MgCl2, 10 D-Glucose, 10 HEPES, pH = 7.0). The animals were heated with a heating pad during the surgery and imaging to keep the body temperature at 37℃. Warmed Ringer solution was dropped on the exposed spinal cord and DRGs to keep the moisture and repeatedly changed during the imaging experiment. Animals with the whole spinal stabilization device were fixed under a home-made video-rate 2-photon microscope. A tunable InSight X3 femto-second laser (Spectra-Physics) was set to 940 nm for GCaMP6s imaging. Images were acquired at 32 Hz with an Olympus water-immersion 40x objective at resolution of 0.375 um/pixel.

### Calcium imaging data processing

#### 1-photon recordings at King’s College London

The researcher analysing the data was not blinded to the treatment groups, as the elevated basal fluorescence in the nerve-injured groups made their identity readily apparent. However, the analysis pipeline was fully automated, with the exception of a manual ROI editing step, which only affects overall cell number, rather than baseline fluorescence measurements. Briefly, timelapse recordings were concatenated and scaled to 8-bit in Fiji/ImageJ, Version 1.53. The image analysis pipeline Suite2P (v0.12.1)^25^ was utilized for motion correction, automatic region of interest (ROI) detection and signal extraction. ROIs that were not automatically detected using Suite2ps algorithm were added manually. Further analysis was undertaken with a combination of Microsoft Office Excel 2013, Matlab (2018a) and Python (Version 3.10.11). Three regions of background were selected, and the averaged signal was subtracted from each ROI. To generate normalized ΔF/F0 data, the following calculation was used: ΔF/F0 = (Ft-F0)/F0, where Ft is the fluorescence at time t, and F0 is the fluorescence average over the first 2s (∼8 frames) of recording. ΔF/F0 is expressed as a percentage. To avoid aberrant amplification because of small F0 values in some neurons (eg, low basal fluorescence), when it was <1, F0 in the denominator, but not in the numerator, was set to 1.

The area of each neuron in the L4 DRG was estimated by using the radius extracted with Suite2P. Cells were grouped into small (≤500µm2), medium (500µm2 - 1000µm2) and large-sized (>1000µm2) neurons.

To decide whether neurons were responding to electrical or mechanical stimulation, the period immediately before the stimulus was applied (20 frames or ∼5.5s) was considered as baseline. If ΔF/F0 during the event period reached a value 8 standard deviations greater than the immediate baseline period for 5 consecutive frames, the neuron was classed as responding to that stimulus. Neurons with spontaneous activity were identified using a trained machine learning classifier^26^.

#### 1-photon recordings at John Hopkins

Raw image stacks were imported into FIJI (NIH) for processing and analysis. To correct for small movements during image acquisition, optical planes acquired at successive time points were registered using a cross-correlation-based image alignment plugin. Regions of interest were selected using the freehand selection tool in Fiji (ImageJ). For each ROI, baseline fluorescence (F₀) was calculated as the average background-subtracted mean pixel intensity across all 15 frames (approximately 105s) acquired in each experiment. The mean baseline fluorescence was calculated for each experiment. The researcher carrying out ROI section and fluorescence analysis was blinded to the treatment groups.

#### 2-photon recordings at Université Laval

The recorded images were processed and analysed as previously reported^2^. Briefly, the RAW image sequences were first converted into TIFF format in ImageJ. Then rigid body translation alignment based on the 2D cross-correlation was performed with a custom-built MATLAB (MathWorks) function to correct for movement (image registration). A rectangular region of interest (ROI) in a region without any visible neuron was drawn as background ROI. The average pixel value inside the background ROI for each frame was subtracted from every pixel in the corresponding frame to remove excess noise. Then small rectangular ROIs were placed manually in the cytoplasm of individual visible neurons. The average fluorescence intensity of a given ROI, Ft, was measured by averaging pixel values inside the ROI. Then F0, the fluorescence value at baseline, was calculated as the average of the first two seconds of Ft. Processing was performed using custom functions written in MATLAB. The investigator performing the analysis was not blinded to experimental group allocation. However, basal fluorescence was not an outcome measure under investigation at the time of analysis.

### Ratiometric indicator data processing

For Twitch-2B ratiometric calcium sensor experiments, timelapse data were analysed with Suite2p as described above. A python script was used to calculate the YFP/CFP ratio. To avoid aberrant amplification of the ratio, i.e. when CFP values were <1, CFP values were set to 1. A response to stimulation was defined as a ≥20% increase in the average YFP/CFP ratio during the event compared to the baseline.

For analysis of Z-stacks, maximum intensity projections were generated in ImageJ and CellPose(v2.0)^27^ was used for ROI identification. Cell soma ROIs were then reloaded into ImageJ, neuronal fluorescence signals were extracted and background was subtracted.

### Mechanical stimulation of the peripheral terminals

Neurons in the hind paw were stimulated via mechanical stimulation. Specifically, mechanically sensitive afferents in the hind paw were identified by pinching the paw in different positions, using a pair of serrated forceps.

### Electrical stimulation

In some experiments, after recording the baseline activity, electrical stimulation was applied to the plantar surfaced of the hind paw as previously described^28^. Briefly, a current stimulator (Digitimer, UK) was used to deliver square wave current pulses of 15mA and 15ms to activate the terminals of both A- and C-fibre neurons.

In some experiments, electrical stimulation was applied to the sciatic nerve above the injury site to activate sensory neurons. This was performed after recording the baseline activity and mechanical stimulation, before and after lidocaine application to the DRG, or at the end of the experiment to identify all live/responding neurons in the field of view. Briefly, the mouse was temporarily removed from the imaging stage and the skin and muscle around the sciatic nerve removed, to allow a small electrical cuff to be placed around the nerve. The area was the covered with mineral oil (Sigma, UK), and the nerve was stimulated with square wave pulses of up to 1ms, 5mA at 5Hz for a duration of 10 seconds.

### *In vivo* lidocaine application

During the last phase of an experiment, the mouse was temporarily removed from the imaging stage, and the silicone elastomer coating the DRG was delicately removed. Lidocaine hydrochloride (Sigma, UK; dissolved in 0.9 % w/v sodium chloride to a concentration of 74 mM, 2 % w/v) was applied for 5-10 minutes to block voltage gated sodium channels in sensory neurons. Lidocaine was removed with a cotton tipped applicator, and the DRG was re-covered in silicone elastomer before returning the mouse to the microscope stage for a final round of imaging.

### Behaviour

The researcher analysing the data was not blinded to the treatment groups, as the dragging of the injured limb in injured animals made their identity readily apparent. Mechanical sensitivity of the hind paws was tested using the simplified up-down (SUDO) method with Von Frey hair filaments^29^. Briefly, mice were placed in a ventilated Plexiglass cage on an elevated wire mesh grid and allowed to acclimatize for 1 hour. Filaments were applied perpendicularly to the hind paw until slight bending occurred for up to 3s or until a response was recorded, defined as a sharp withdrawal of the paw. Starting with the middle filament (0.6g), testing continued using the up-down rules for 5 presentations, and 50% withdrawal thresholds were calculated using the adjusted Dixon formula for SUDO. Tests were performed under low light conditions during the light phase of the animal’s light/dark cycle. Males and females were tested separately, alternating which group was tested first each session. Group allocation was randomised with cage as a blocking factor. We did not address confounders such as order of testing within a group or animal location in the apparatus.

### Western blot

Following a transcardial perfusion of mice with PBS, the L3 and L4 DRGs were quickly extracted and placed in ice cold PBS. Ganglions were washed in PBS, transferred into 0.2% SDS in PBS + protease inhibitors (cOmplete Mini, Roche) and shaken at 70 rotations per minute for 2 hours for extract protein lysate.

Protein lysate samples were diluted 1:4 in Laemmli buffer and boiled at 95°C for 5 minutes. Samples and a protein ladder were loaded onto Novex Tris-Glycine Mini Protein Gels (Invitrogen, UK) and run at 100 V for 1.5 hours. Protein was transferred from the gel to a methanol-activated PVDF membrane on ice. Following 3 x 5 minute washes in wash buffer (Tris buffered saline with 0.1% Tween 20, TBST), the membrane was blocked at room temperature for 1 hour in 5% skimmed milk in TBST. The membrane was probed with an anti-GFP antibody (1:1000, a1112, Invitrogen) overnight at 4°C. Following 3 x 5minute washes in TBST, membranes were incubated in a secondary goat anti Rabbit-HRP antibody (1:5000, Ab205718, Abcam) for 2 hours at room temperature. Following 3 washes, blots were imaged using SuperSignal Chemiluminescent Substrates and imaged on an iBright machine. Blots were stripped in Reblot Plus Strong (Millipore) for 15 minutes, then blocked and incubated with a primary anti-PGP9.5 antibody, following the same steps as above. Densitometric analyses were conducted in Fiji (version 2)^30^.

### Quantification and Statistical analysis

Graphing and statistical analysis was undertaken with a combination of Microsoft Office Excel 2013, R Studio (Version 4.02), GraphPad Prism (Version 10) and SPSS (Version 31.0). Normality was assessed using the Shapiro-Wilk test in Prism. Non-parametric tests were used when data did not meet normality assumptions. Details of statistical tests and sample sizes are recorded in the appropriate figure legend, while observed effects & sensitivity analyses are provided in Supplementary Table 2.

### Data exclusion

Two female mice from the SNI group were excluded after imaging because all three branches were ligated during the surgery by mistake. Spontaneous activity was not assessed in one SNI and one sham mouse due to a breathing artefact that caused large z-plane shifts.

Electrical stimulation failed to elicit visible responses in one Twitch-2B crush experiment (n=1), unlike other nerve crush experiments. Therefore, this experiment was excluded from the analysis of the proportion of neurons responding to electrical stimulation.

## 3. Results

### Spontaneous activity could not be accurately assessed in nerve-injured mice

Chronic pain is believed to be driven in part by spontaneous activity in what should otherwise be silent sensory neurons. Our initial aim was to determine which types of sensory neuron develop spontaneous activity following nerve injury on a population level. For this, the calcium sensor GCaMP6s was virally delivered to sensory neurons in neonatal mice, and *in vivo* 1-photon imaging of the L4 DRG was performed to assess neuronal activity following nerve injury (Figure 1A). Spontaneous activity in nociceptors has been reported as low-frequency discharges(<1Hz) in both rodent models of nerve injury and in individuals with chronic neuropathic pain^14,31^. However, unlike in inflammatory pain models^26,32^, fluorescent fluctuations resembling spontaneous activity were not visible by eye upon examination of the calcium traces or recordings (Supplementary movie 1). We questioned whether this was due to a striking increase in the baseline fluorescence, F0, in injured neurons compared to uninjured and sham conditions (Figure 1B-D). To test this, the sciatic nerve was electrical stimulated at 0.2Hz to induce individual calcium transients, mimicking that of low frequency spontaneous activity. Our activity detection tool accurately identified low frequency electrical stimulation in sham mice (80.3% +/- 4.8, n=2 mice; Supplementary figure 1A&B), a result consistent with our previous findings in uninjured mice^32^. In contrast, calcium transients were not visible by eye upon examination of the recordings and could not be accurately detected in SNI mice (mean = 51.9% +/- 1.9 of neurons detected from n=3 mice; Supplementary figure 1A&B). We therefore could not assess spontaneous activity in injured neurons in our dataset. Uninjured neurons of SNI DRG showed basal fluorescence levels comparable to controls (Figure 1D) and could therefore be reliably assessed: within them, the proportion of neurons with spontaneous activity (mean = 4.0% +/-0.8, n=9) was similar to that of controls (mean = 3.5% +/-0.9, n=7, p = 0.72, unpaired t-test; Supplementary figure 1C).

**Figure 1.**
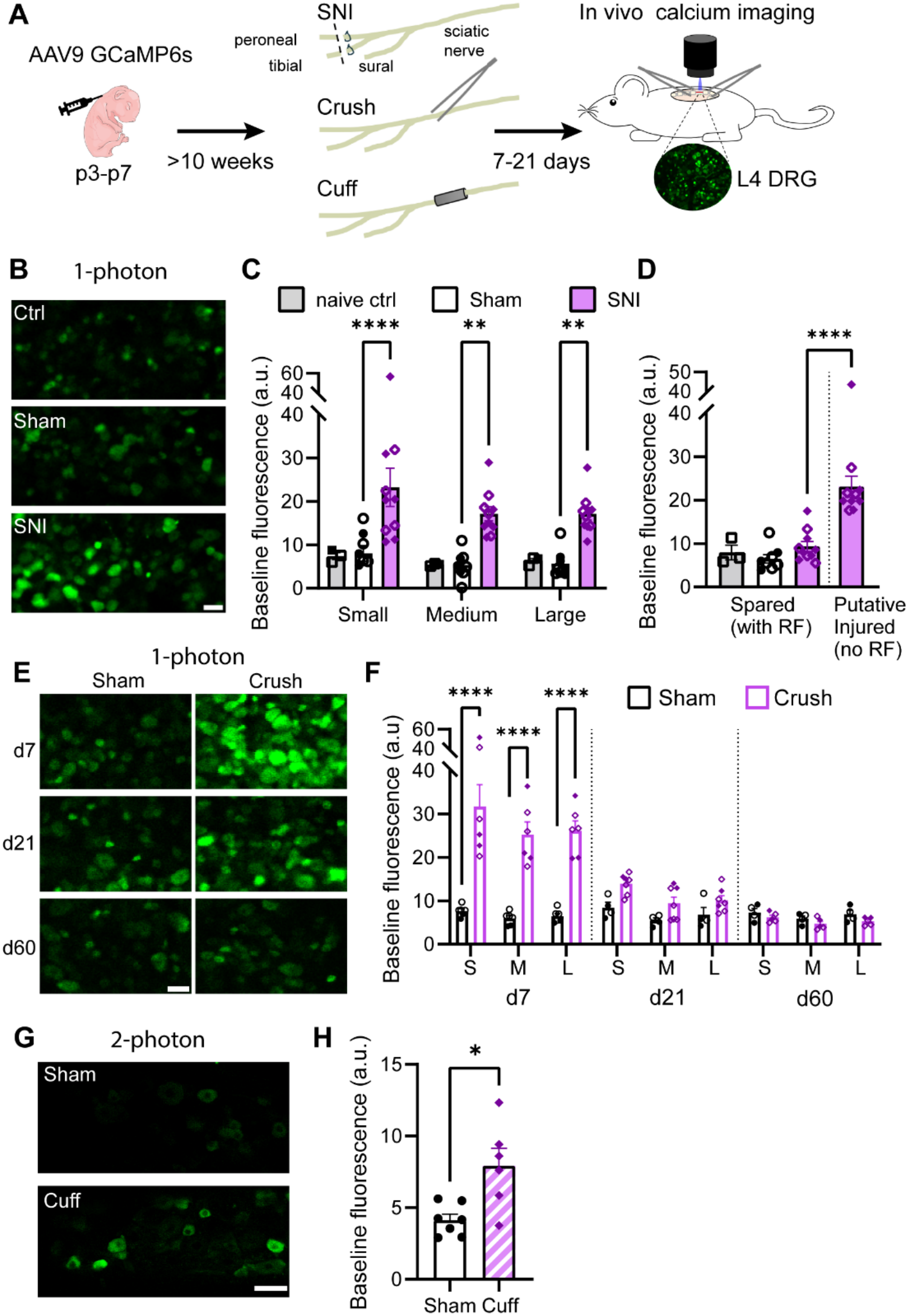
Basal neuronal GCaMP6s fluorescence is increased following nerve injury. A) Schematic of experimental paradigm. B) Representative images taken at baseline from GCaMP6s *in vivo* confocal imaging recordings in control (top), sham (middle) and spared nerve injury (SNI - bottom) mice. C&D) Average baseline fluorescence of neurons grouped by size (C) and by presence of a mechanical receptive field (RF) in the hind paw for SNI experiments (D). E) Representative images taken at baseline from GCaMP6s *in vivo* confocal imaging recordings in sham (left) and nerve crush (right) mice at day 7, day 21 and day 60 post crush. F) Average baseline fluorescence of neurons grouped by size for nerve crush experiments. S=Small M=Medium, L=Large sized neurons. G) Representative images taken at baseline from GCaMP6s *in vivo* imaging 1-photon recordings in sham and cuff mice. H) Average baseline fluorescence of neurons in the cuff experiments. For all graphs, each point represents the average neuronal fluorescence from a single animal. Graphs show mean + SEM. Filled symbols = males; open symbols = females. N=5-10/group. Scale bar = 50 µm. **** p<0.0001, ** p<0.01, * p <0.05 Bonferroni corrected post hoc comparisons following a 2-way ANOVA (C), 1-way ANOVA (D), or mixed-design ANOVA (F).

### Nerve injury causes an increase in baseline GCaMP6s fluorescence

We next focused on characterizing the increased GCaMP6s fluorescence we observed in more detail. Following SNI, basal GCaMP6s signal was elevated independent of neuron size (2-way ANOVA, main effect of SNI: F (2,54) = 28, p<0.0001; no interaction between SNI & cell size: F (4,54) = 0.3, p=0.89; n=8-10/group, Figure 1C). Neurons that were presumed injured in SNI mice, i.e. showed no response to hind paw squeeze, had significantly increased baseline fluorescence (mean = 23.1, +/- 2.4) compared to spared neurons within the same DRG (mean = 9.4 +/- 1.2, p<0.0001, 1-way ANOVA with Bonferroni post hoc; n=10; Figure 1D). In contrast, spared SNI neurons had fluorescence levels comparable to sham controls (mean = 6.5 a.u. +/- 0.98; p = 0.99; Figure 1D). Similar changes were observed following nerve crush, with neuronal GCaMP6s fluorescence significantly elevated in crush mice compared to sham across all cell sizes (three-factor linear mixed-effects model, main effect of treatment: F (1,26) = 28, p<0.0001; no interaction between treatment & cell size: F(2,26) = 1.3, p=0.28, n = 4-6/group, Figure 1E-F). Changes to neuronal fluorescence varied over time (significant interaction between treatment & time: F (2,26) = 20.9, p<0.0001, n=4-6/group): the signal was elevated at day 7 after nerve crush (p < 0.0001, Bonferroni post hoc across all neuron sizes; Fig. 1F), remained numerically increased until day 21, and returned to sham levels by day 60 (Fig. 1F). The timeline of these changes mirrored patterns of regeneration inferred from mechanical sensitivity testing and from *in vivo* imaging data: at day 7 following crush, when fluorescence was elevated compared to sham, mice were hyposensitive to mechanical stimulation, and a minority of neurons within any given DRG responded to hind paw pinch (Supplementary Figure 2A&B). Meanwhile, by day 21, mechanical hyposensitivity was no longer evident, and a much larger percentage of neurons were responding to hind paw pinch. Finally, by day 60, hind paw responsiveness had normalized, and nerves had presumably regenerated, with a concomitant return to baseline fluorescence levels (Figure 1E&F).

To validate these findings, we re-analysed 2-photon *in vivo* calcium imaging acquired in an independent laboratory before our own experiments had taken place. Changes to neuronal fluorescence were not as apparent by eye in 2-photon recordings, presumably due to the narrow z-plane (∼2 µm) compared to confocal imaging. However, upon analysis, baseline neuronal GCaMP6s signal was clearly elevated following cuff-injury compared to sham (p = 0.02, unpaired t-test; Figure 1G&H).

In summary, regardless of imaging mode (1- or 2-photon) and nerve injury model (SNI, crush and cuff-injury), damage to peripheral sensory neurons increased basal neuronal GCaMP6s fluorescence.

### Injury induced increases in GCaMP6s fluorescence are not mediated by voltage gated sodium channels

To determine if increased baseline GCaMP6s fluorescence was caused by neuronal depolarisation, the voltage gated sodium channel (Nav) blocker lidocaine (2% w/v) was applied to the DRG. To confirm lidocaine-induced conduction block, the nerve was stimulated before and after drug application. Before lidocaine application, electrical stimulation of the sciatic nerve in between injury site and DRG caused increases in neuronal GCaMP6s fluorescence in SNI mice (Figure 2A&B). Following lidocaine application to the DRG, electrically induced increases in fluorescence were blocked (mean = 99.7% +/- 0.21, n=6; Figure 2C). In contrast, baseline levels of fluorescence remained elevated following lidocaine application (21.9 a.u. +/- 2.3 pre-lidocaine & 23.3 a.u. +/- 4.9 post-lidocaine; P=0.32, paired t-test; Figure 2D&E), suggesting that changes to baseline GCaMP6s signal are not mediated by Nav channels.

**Figure 2.**
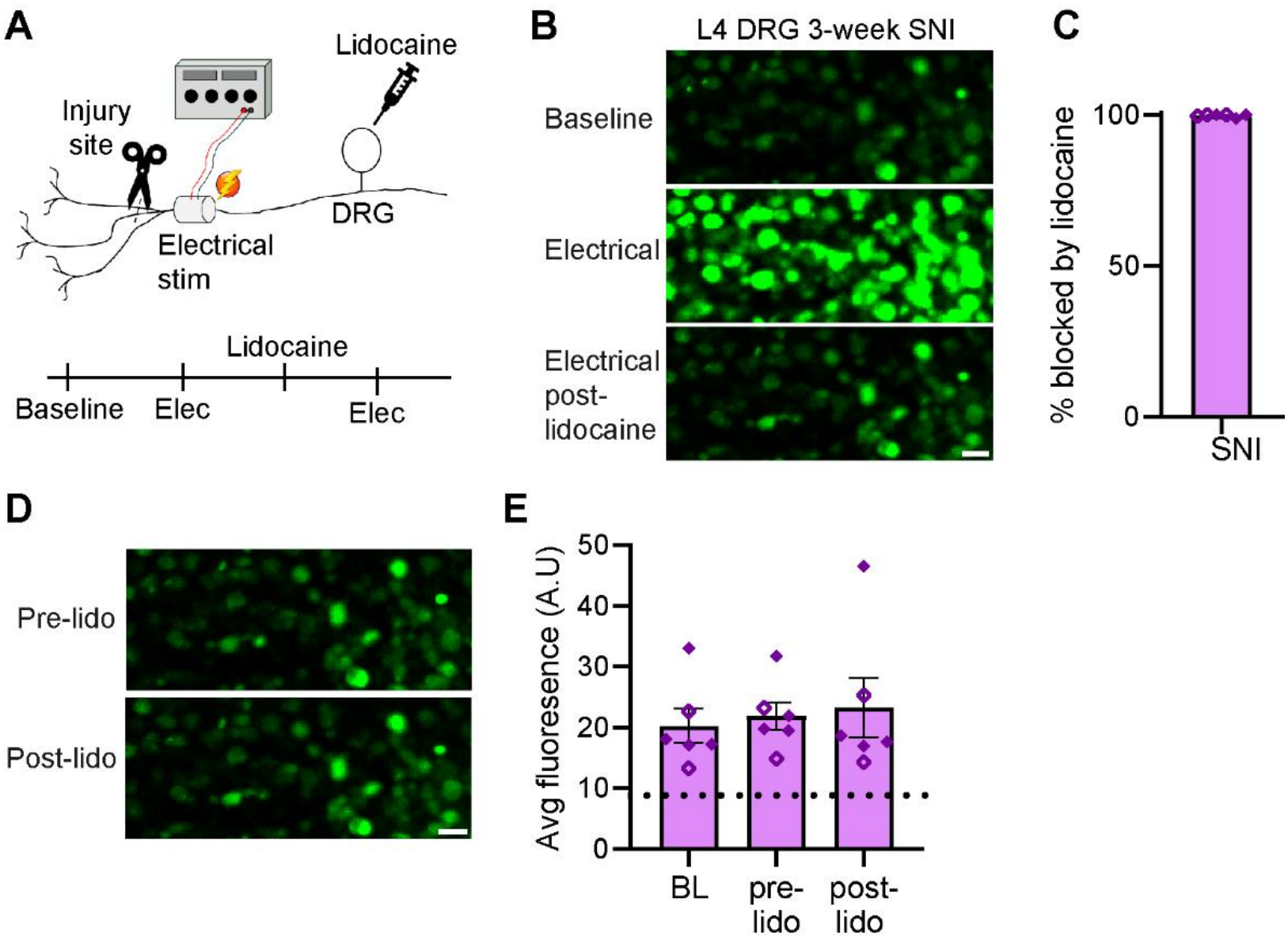
Blockade of voltage gated sodium channels does not attenuate increase GCaMP6s fluorescence. A) Schematic of experimental set up – Electrical stimulation was applied to the sciatic nerve between the nerve injury site and the dorsal root ganglion (DRG) before and after lidocaine application to the DRG. B) Representative images from GCaMP6s *in vivo* confocal imaging recordings in SNI mice at baseline (top), during electrical stimulation (middle) and following lidocaine (bottom). C) Proportion of neurons that responded to electrical stimulation before lidocaine application and were subsequently blocked by lidocaine. D) Representative images of baseline GCaMP6s recordings in SNI mice before (top) and after (bottom) lidocaine application. E) Average neuronal fluorescence in SNI mice at baseline, pre-lidocaine and post-lidocaine application. Dotted line represents average in sham mice. For all graphs, each point represents the average neuronal fluorescence from a single animal. Graphs show mean + SEM. Filled symbols = males; open symbols = females. N=6/group. Scale bar = 50 µm

### Injury induced increases in GCaMP6s fluorescence are not mediated by increased intracellular calcium

Next, we questioned whether increased GCaMP6s fluorescence was due to an injury-induced increase to the level of intracellular calcium. To test this hypothesis, we utilised the isosbestic point of GCaMPs (∼400-405nm), at which emitted fluorescence is essentially independent of, or very slightly negatively correlated with, calcium ion concentration^5^. To confirm this phenomenon for GCaMP6s in sensory neurons, the sciatic nerve was electrically stimulated whilst exciting at calcium dependent (488nm-excitation) and calcium independent (405nm-excitation) wavelengths within the same experiment. As expected, electrically induced increases in intracellular calcium caused GCaMP6s fluorescence to increase at 488nm-excitation (mean DF/F 502.6% +/-22.1, n=179 neurons from n=1 mouse), whereas the fluorescent signal was somewhat decreased when applying the same stimulation at 405nm-excitation (mean DF/F -34.5% +/-1.3; Supplementary movie 2 & Supplementary figure 3), consistent with the slightly inverse relationship at the isosbestic point^5^. Assuming similar GCaMP6s expression between groups, if the increased 488-nm fluorescence observed after nerve injury reflected elevated intracellular calcium levels, 405-nm fluorescence would be expected to be similar to, or slightly lower than, that observed in sham mice. However, baseline GCaMP6s fluorescence was increased in neurons from SNI mice (mean = 25 a.u. +/- 1, n=2) compared to sham (mean = 9.1 a.u. +/- 0.4) when exciting at 405nm (Figure 3A-B), suggesting that increased intracellular calcium levels are not a major contributor towards this effect in nerve-injured neurons. Similar results were produced in a separate cohort of SNI mice (Supplementary figure 4), and in crush mice (Figure 3C-D).

**Figure 3.**
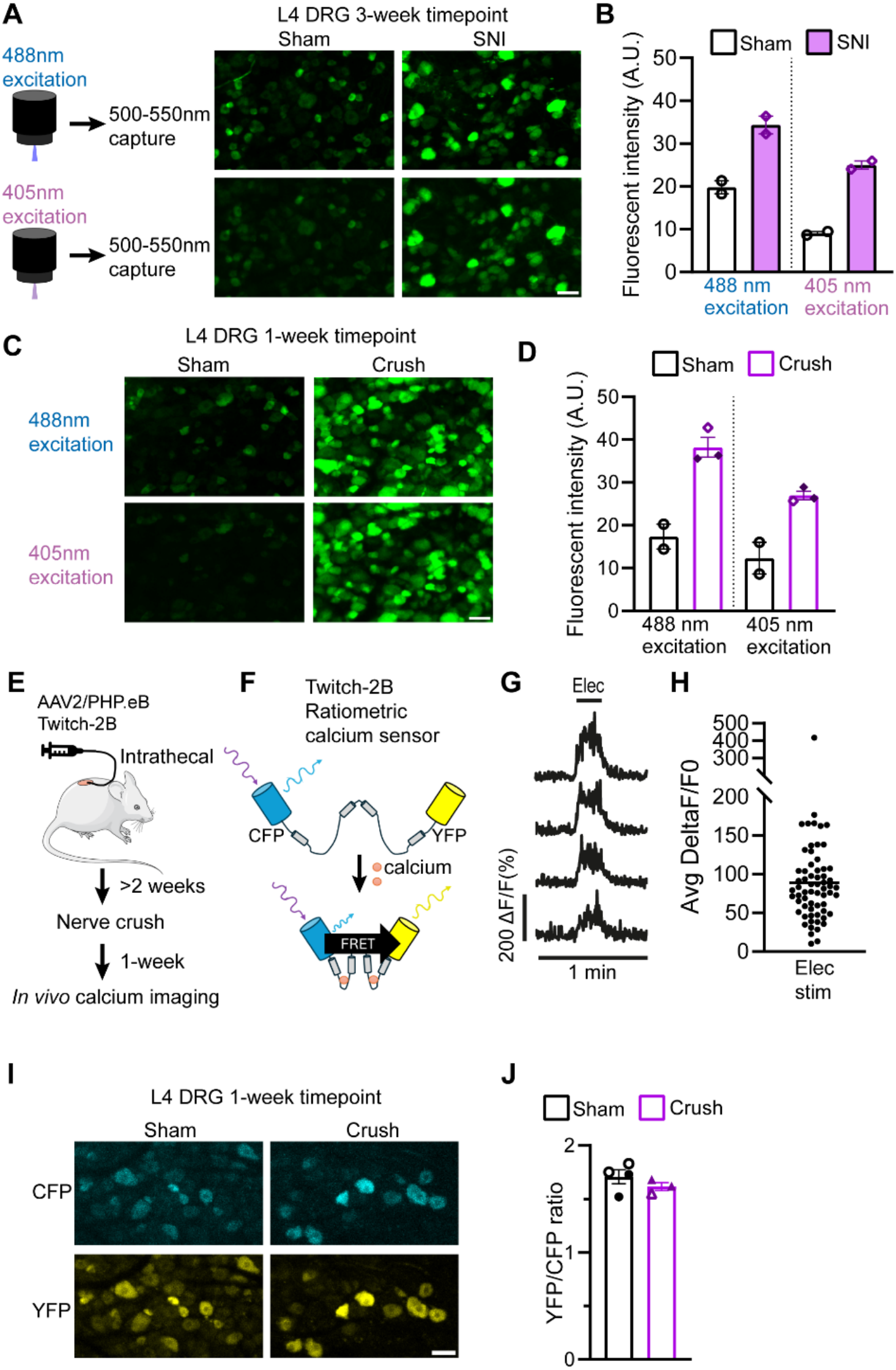
Nerve injury induced changes to GCaMP6s fluorescence are not mediated via increased intracellular calcium levels. A&C) Representative *in vivo* confocal images of neuronal GCaMP6s signals recorded using excitation wavelengths of 488 nm (top panels) and 405 nm (bottom panels) in sham-operated (A&C - left), SNI (A - right) and crush (C – right) mice. B&D) Average neuronal fluorescence measured when exciting at 488 nm and 405 nm in SNI (B) and Crush (D) mice. N=2/group. E) Experimental schematic for imaging experiments with calcium sensor Twitch-2B. F) Schematic illustrating the mechanism by which Twitch-2B responds to changes in calcium ion concentration. G) Example traces show responses to electrical stimulation of the sciatic nerve. H) Average delta F/F0 of neuronal responses during suprathreshold electrical stimulation of the sciatic nerve. Each point represents a neuron, n=64 neurons from n=3 mice. I) Representative *in vivo* confocal images of neuronal Twitch-2B fluorescence in sham (left) and nerve crush (right) mice. J) YFP/CFP ratio for Twitch-2B in nerve crush mice. N=3/group. For all graphs except G), each point represents a single animal. Graphs show mean +/- SEM. Filled symbols = males; open symbols = females. Scale bar = 50 µm

To corroborate these findings, we also performed experiments using a ratiometric calcium sensor - Twitch 2B^33^, to compare the level of basal calcium within DRG neurons (Figure 3E). With increasing calcium concentration, Twitch-2B YFP fluorescence increases, while CFP fluorescence decreases (Figure 3F). We confirmed Twitch-2B function by applying suprathreshold electrical stimulation (1ms 5mA square wave pulses at 5Hz) to the sciatic nerve: most neurons responded to electrical stimulation (70.3% ± 0.03, n = 3), with a mean increase in response of 89.1% +/- 7.2 during stimulation (Figure 3 G&H). As expected, based on previous experiments in GCaMP mice following nerve crush (Supplementary figure 1), no responses were observed in the DRG upon hind paw stimulation, but most neurons responded to electrical stimulation of the nerve (70.1% +/- 0.04, n=2; Supplementary figure 5), confirming the nerve crush. At baseline, the YFP/CFP fluorescent ratios were similar between sham (mean = 1.71 +/- 0.1) and nerve crush mice (mean = 1.62 +/- 0.04; p=0.33 unpaired t-test; Figure 3I&J), suggesting that calcium is not increased in injured neurons. Consistent with this, absolute CFP and YFP fluorescence intensities were comparable between sham and crush mice (CFP: 218.1 ± 19.5 vs. 191.6 ± 19.3 a.u.; YFP: 392.5 ± 46.5 vs. 328.9 ± 41.6 a.u.; n = 3-4).

### Nerve injury alters the fluorescence of a pH-sensitive fusion protein

The fluorescence of genetically encoded calcium indicators is also sensitive to changes in pH^5^. To determine whether injury-induced increases in neuronal GCaMP fluorescence are caused by increases in pH, Topaz 69M Cerulean - a pH sensitive fusion protein, was expressed in sensory neurons via a viral approach (Figure 4A). Topaz Q69M cerulean is a derivative of the ratiometric chloride sensor SuperClomeleon; the Q69M mutation renders Topaz insensitive to chloride ions, whilst retaining some sensitivity to hydrogen ions^34^. An increase in pH (i.e. a decrease in [H⁺]) leads to reduced quenching of Topaz YFP fluorescence (pKₐ = 5.7), whereas Cerulean CFP is less sensitive to changes in [H⁺] (pKₐ = 4.7; Figure 4B). Thus, we hypothesised that YFP fluorescence would increase, whereas CFP fluorescence would remain constant if nerve injury increased intracellular pH.

**Figure 4.**
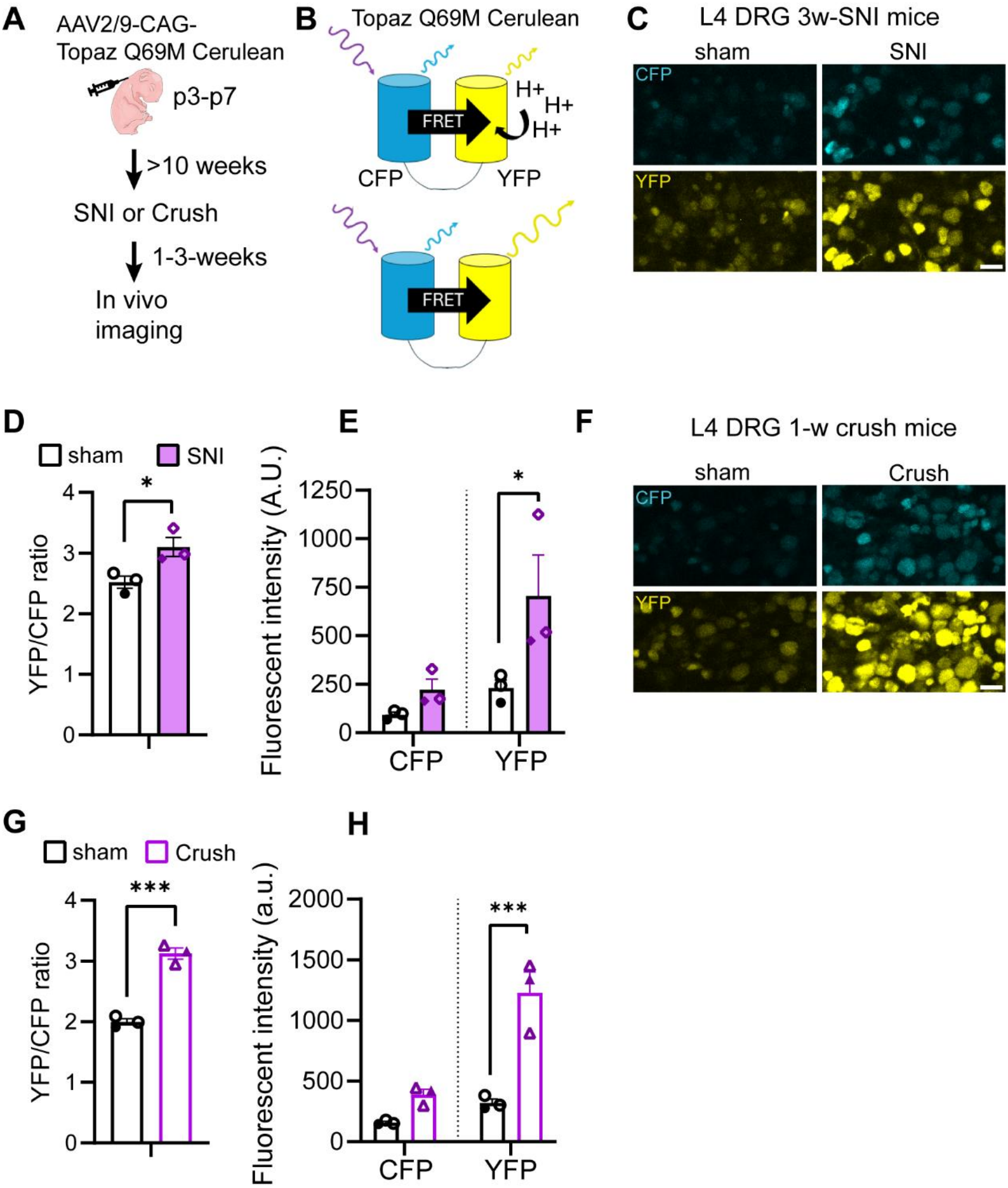
Fluorescence increases in Topaz Q69M Cerulean following nerve injury. A) Experimental schematic. B) Diagram of Topaz Q69M Cerulean sensor - Topaz fluorescence is quenched at lower pH values; Cerulean is less sensitive to pH. C) Representative images of neuronal Cerulean (CFP- top) and Topaz (YFP- bottom) fluorescence in sham (left) and SNI (right) mice. D&E) Average neuronal fluorescence of CFP and YFP (D) and the YFP/CFP ratio (E) for Topaz Q69M Cerulean in sham and SNI mice. F) Representative images of neuronal Cerulean (CFP- top) and Topaz (YFP- bottom) fluorescence in sham (left) and crush (right) mice. G&H) Average neuronal fluorescence of CFP and YFP (G) and the YFP/CFP ratio (H) for Topaz Q69M Cerulean in sham and crush mice. Graphs show mean + SEM. Filled symbols = males; open symbols = females. N=3/group. D&G) *** p<0.001, * p <0.05, unpaired t-test. E&H) * p <0.05, *** p <0.001Bonferroni corrected post hoc comparisons following a 2-way ANOVA. Scale bar = 50 µm.

At 3 weeks following SNI, the YFP/CFP ratio (mean = 3.1 +/- 0.2) was significantly increased compared to sham mice (mean 2.5 +/- 0.1, p = 0.035, unpaired t-test, n=3; Figure 4C&D). The change in ratio reflected an increase in YFP fluorescence in SNI mice (mean = 705.8 a.u. +/-210.1) compared to sham mice (231.2 a.u. +/-41.2; p = 0.032, Bonferroni post hoc following 2way ANOVA; Figure 4E). These data suggest that a reduction in hydrogen ion concentration (increase in pH) might be responsible for the observed fluorescent changes. However, unexpectedly, based on the hydrogen ion sensitivity of cerulean, there was also an increase in the fluorescence of CFP following SNI (mean = 222.2 a.u. +/- 53.4) compared to sham (mean = 92.9 a.u. +/-13.1; Figure 5E). Similarly, at 7 days following nerve crush, the YFP/CFP ratio (mean = 3.1 +/- 0.1) was significantly increased compared to sham mice (mean = 2 +/- 0.1, p = 0.0004, unpaired t-test, n=3; Figure 4F&G). Again, this change reflected increased YFP fluorescence in nerve crush mice (mean = 1229.1 a.u. +/- 170) compared to sham (mean = 319.4 a.u. +/- 31.5; p = 0.0002, Bonferroni post hoc following 2way ANOVA), but the CFP fluorescence was also increased (Sham mean =157.4 a.u. +/- 10.1, Crush mean = 387.5 a.u. +/- 45.1; Figure 5H). The unexpected increases in CFP fluorescence suggest increased levels of the fusion protein and confound the interpretation of the changes in YFP fluorescence.

**Figure 5.**
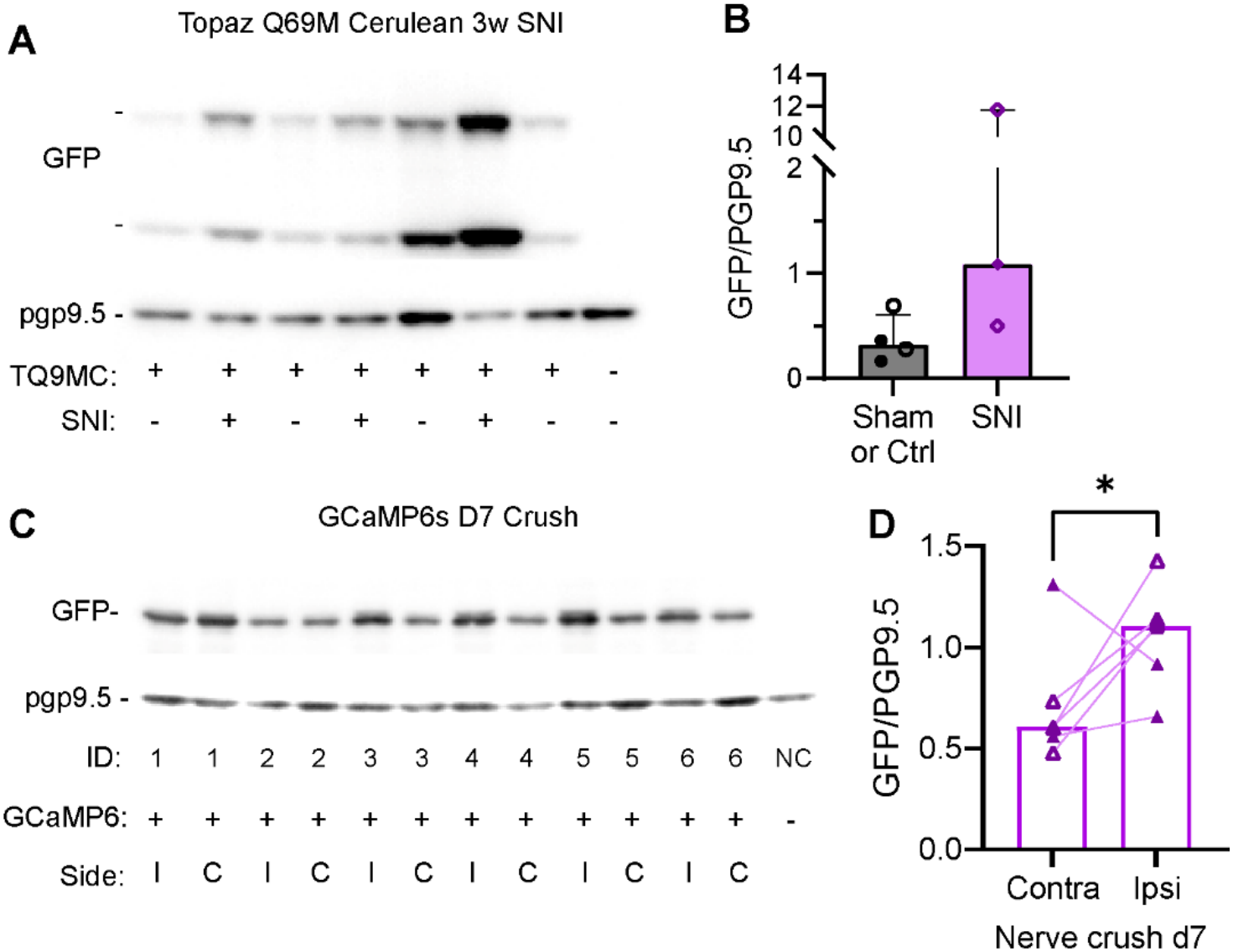
GCaMP6s protein is increased following nerve injury. A) Western blot of DRG protein lysate extracted from Topaz Q69M Cerulean mice following spared nerve injury (SNI) or sham procedures. An anti-GFP antibody was used to measure Topaz Q69M Cerulean protein levels. PGP9.5 was used as a control. Anti-GFP immunoblotting for Topaz Q69M Cerulean revealed 2 bands at ∼57 and ∼25 kDa. B) Graph shows the densitometry data for GFP normalised to PGP9.5, n=3-4 mice/group C) Western blot of protein lysate extracted from ipsilateral (I) and contralateral (C) DRGs of GCaMP6s mice (IDs: 1-6) following crush injury. An anti-GFP antibody was used to measure GaMP6s; specificity was confirmed using DRG protein lysate from a naïve mouse (NC). D) Graph shows the densitometry data for GFP normalised to PGP9.5, Graphs show mean +/- SEM. *p < 0.05 Wilcoxon test. n=6 mice. Filled symbols = males; open symbols = females.

### Nerve injury leads to increased GCaMP6s protein levels in sensory neurons

To verify whether GCaMP6s protein was increased in neurons of nerve-injured mice, Western blots were performed on DRG protein lysates. Blots were initially run on samples collected from the DRGs of Topaz Q69M cerulean mice injured by SNI. These preliminary data suggested that nerve injury may increase Topaz Q69M Cerulean protein expression, as the mean Topaz Q69M Cerulean:PGP9.5 protein ratio was higher in SNI mice than in sham controls (sham: 0.37 ± 0.10; SNI: 4.5 ± 3.7; Figure 5A,B). However, Topaz Q69M levels were highly variable between mice, presumably because of inter-animal differences in the proportion of neurons transduced by the virus, and loss of some neurons following nerve-injury^35^. We therefore chose a within-animal design to examine protein expression in an independent cohort of GCaMP6s-transduced mice: comparing DRGs ipsilateral and contralateral to the injury site, with a neuronal loading control (PGP9.5) to account for potential injury-induced cell death. At 7 days following nerve crush, the ratio of GCaMP6s:PGP9.5 protein in ipsilateral DRGs (median = 1.1, IQR 0.36) was significantly increased compared to that of the contralateral side (median = 0.61, IQR 0.34, p = 0.047, Paired Wilcoxon test, n=6/group; Figure 5C&D).

### Nerve injury does not alter neuronal GCaMP6s fluorescence in a transgenic mouse line

To verify whether nerve-injury induced increases in GCaMP6s protein are specific to virally mediated expression via AAV9, we contacted another *in vivo* imaging group who recently published a similar study in transgenic mice^21^. Baseline neuronal fluorescence levels were similar in naïve (mean = 9.6 +/- 1.1) and SNI GCaMP6s transgenic mice (mean = 10.8 +/- 1.1; p = 0.46, unpaired t-test; n=8/group, Figure 6A-C). These findings support the conclusion that the increased baseline fluorescence observed in virally transduced mice is not an inevitable consequence of nerve injury itself, but instead reflects changes associated with AAV-mediated GCaMP6s expression.

**Figure 6.**
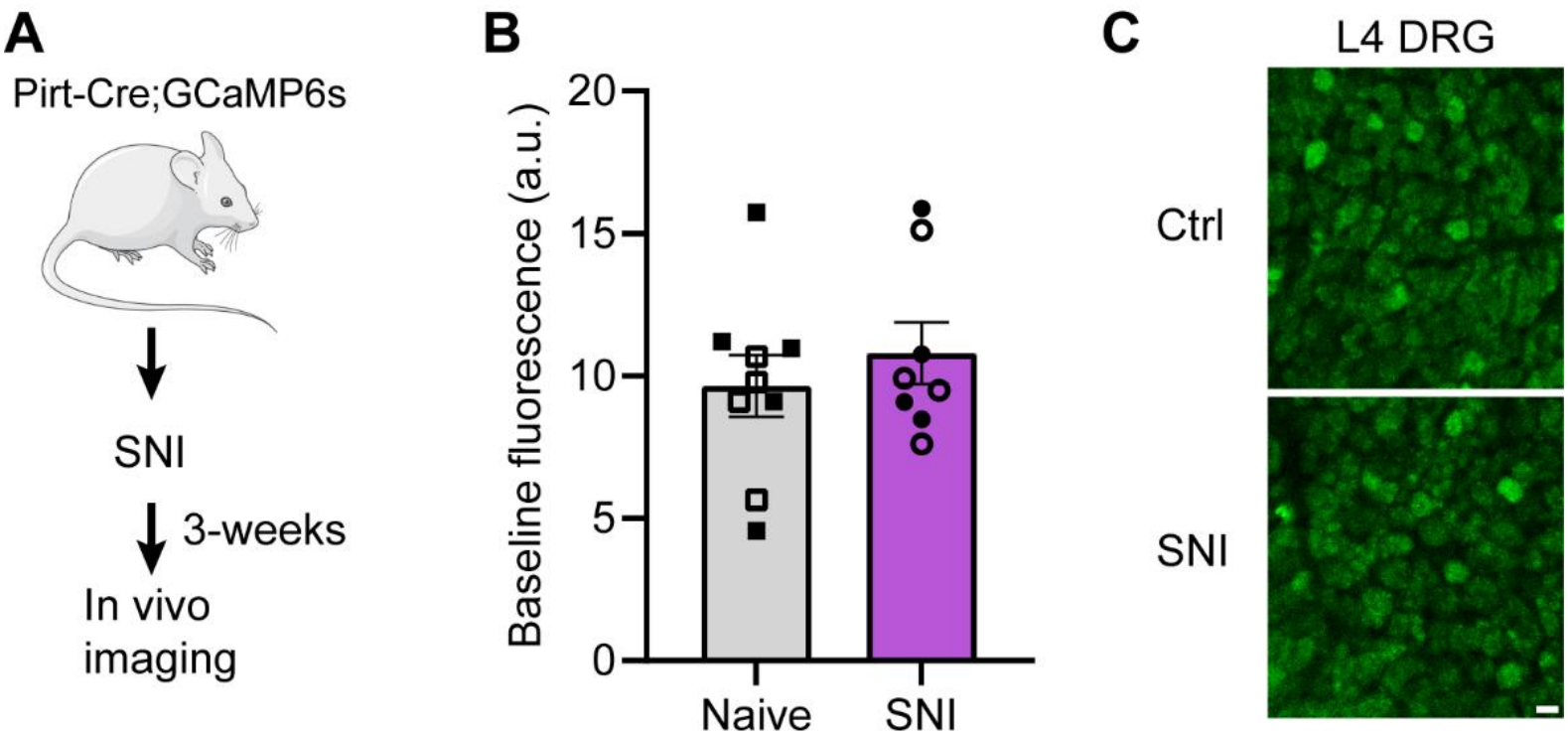
Fluorescence is similar between naïve and SNI transgenic GCaMP6s mice. A) Experimental schematic. B) Average baseline fluorescence of neurons for naïve and SNI mice C) Representative images taken at baseline from transgenic GCaMP6s *in vivo* 1-photon imaging recordings. Graph shows mean +/- SEM. Filled symbols = males; open symbols = females. N=8-9/group. Scale bar = 50μm

## 4. Discussion

In this study, we observe a robust increase in basal GCaMP6s fluorescence in sensory neurons following different models of nerve injury: crush, cuff-injury and SNI in mice expressing AAV9-delivered GCaMP6s. Increased baseline GCaMP fluorescence was not attenuated by blocking voltage-gated Na⁺ channels, suggesting that the effect is not driven by depolarisation and consequent Ca²⁺ influx. Consistent with this, our experiments examining intracellular Ca²⁺ levels suggest that increased Ca²⁺ is not the primary cause. Instead, Western blot analysis of DRG protein lysate from nerve injured DRGs showed increased GCaMP6s protein levels in mice expressing virally delivered GCaMP6s. In contrast, there was no difference in the baseline levels of GCaMP6s fluorescence in Pirt3Cre;GCaMP6s transgenic mice suggesting that injury-induced increases in GCaMP protein levels are limited to when GCaMP is expressed via AAVs.

The initial aim of our study was to assess whether injured or uninjured sensory neuron develop spontaneous activity following nerve injury. Electrophysiological studies examining spontaneous activity in nerve injury models find increased activity in A- and C-fibre sensory neurons^36–38^. However, increased activity is mostly detected at acute timepoints (< 3 weeks) following nerve injury, and levels are highly variable between studies^14^. In experiments in virally labelled GCaMP6s mice we observed increased baseline fluorescence in injured neurons, which was not mediated by spontaneous activity because it remained elevated following block of voltage gated sodium channels. Spontaneous activity could not be accurately assessed in injured neurons using our trained machine learning classifier because of the raised F0. In uninjured neurons, that had F0 levels resemblant of controls, the proportion of neurons with spontaneous activity was similar between sham and SNI mice. Our data contrast with a recent *in vivo* imaging study that found ∼50% of the spontaneously activity was in uninjured neurons following SNI in transgenic GCaMP6s mice^21^. This discrepancy may reflect differences in neuronal sampling, as AAV9-GCaMP6s labels only ∼50% of sensory neurons, with a slight bias towards smaller neurons^39^ and a clear bias against some molecular sub-populations e.g. TH+ neurons are poorly labelled^40^.

Our data suggest that raised intracellular calcium in nerve-injured mice does not mediate increased GCaMP6s fluorescence. Increased fluorescence persisted in nerve injured mice when measured at an excitation wavelength that is slightly negatively correlated with intracellular calcium levels. Additionally, the YFP/CFP ratio in the ratiometric Twitch-2B calcium sensor, which accounts for differences in expression levels between different neurons and mice, was similar between nerve injured and sham mice. The lack of increased intracellular Ca²⁺ is consistent with findings from a previous axotomy study^41^, which used a more precise measurement and reported a decrease, rather than an increase, in intracellular Ca²⁺ levels in injured neurons.

Topaz Q69M-Cerulean is a pH-sensitive fusion protein derived from the chloride sensor SuperClomeleon^5^. The Q69M mutation abolishes chloride sensitivity while retaining sensitivity to hydrogen ions, enabling its use as a reporter of intracellular pH changes. Nerve injury increased Topaz Q69M (pKₐ = 5.7)^42^ fluorescence, which might suggest intracellular pH is increased. However, similar changes were observed in the less pH sensitive Cerulean (pKₐ = 4.7)^43^, and since the resting intracellular pH of DRG sensory neurons is much greater than this value (estimated ∼7.2^44,45^), the observed fluorescence changes are unlikely to reflect an increase in pH. As a result, intracellular pH could not be reliably compared between sham and nerve-injured mice with Topaz Q69M-Cerulean. Furthermore, fluorescence was not increased following nerve injury in Twitch-2B, which contains cpVenus (pKₐ = 6.0) ^46^. As cpVenus has a pKₐ similar to Topaz Q69M (pKₐ = 5.7), an increase in intracellular pH would be expected to increase Twitch-2B fluorescence. The absence of such an effect further argues against intracellular pH as the explanation for the increased fluorescence observed in AAV-mediated GCaMP6s mice. Direct evidence for changes in intracellular pH of sensory neurons following nerve injury remains limited.

Western blotting experiments in mice with AAV9-mediated GCaMP6s expression showed that GCaMP6s protein levels were increased in the DRGs of nerve injured mice. The absence of increased baseline GCaMP6s fluorescence in nerve-injured transgenic mice suggests that the protein increases are specific to AAV-mediated transgene expression and may be related to AAV9, as baseline fluorescence was also unchanged in nerve-injured Twitch-2B-expressing mice delivered using the PHP.eB serotype.

Why do protein levels of virally expressed GCaMP6s and Topaz Q69M-Cerulean increase following nerve injury? Changes in GCaMP protein levels following nerve injury may reflect injury-induced alterations in transcription ^8,9^, translation^47^, and/or protein homeostasis^48^. A clue as to the underlying mechanism might stem from differences in how GCaMP is expressed. In the floxed GCaMP6s mice used in this study, the GCaMP6s transgene is integrated into the Rosa26 locus of the mouse genome to generate a knock-in mouse with exactly one copy of GCaMP6s. In contrast, AAV-mediated GCaMP expression results from vector genomes that can form stable circular episomes^49,50^ or integrate into the mouse genome^51–53^. Each cell will be infected with varying levels of AAV particles and may end up containing a range of transgene copies. Both the knock-in line and the AAV9-GCaMP6s construct use the CAG promoter, making it more likely that any differences are due to copy number variation and/or differences in genomic context. In particular, episomal AAV genomes may be subject to different chromatinisation and/or epigenetic regulation^54^. The AAV capsid can also influence the epigenetic state of vector genomes and their transcriptional activity^55^. This may help explain why increased fluorescence was observed following AAV9-mediated delivery but not following delivery of the AAV2/PHP.eB Twitch-2B vector, suggesting that the effect may depend on AAV serotype.

Increased GCaMP6s protein within neurons likely leads to increased calcium buffering, thereby altering intracellular calcium homeostasis and intracellular signalling pathways. Increased calcium buffering changes the amplitude and kinetics of calcium transients and likely explains why it was harder to detect transients produced from single action potentials in our experiments^56,57^. Moreover, increased GCaMP calcium buffering likely affects other calcium dependent events, such as vesicle release from synapses^58^. Intracellular signalling pathways dependent on calcium may also be affected.

Although most studies using in vivo calcium imaging to study functional changes in sensory neurons use transgenic GCaMP mice (see ^59^for review), some studies have used AAV9-expressed GCaMPs to study functional changes occurring within sensory neurons following nerve injury^60,61^. It might be useful to interpret the results of these experiments in light of our findings; specifically, it might be worth considering if there was potential for injury-induced changes in GCaMP expression to influence fluorescence measurements independent of changes to neuronal activity.

Our study has several limitations. First, although GCaMP6s protein expression was examined, GCaMP6s mRNA levels were not measured; therefore, we cannot determine whether the observed changes in fluorescence were caused by changes to GCaMP6s transcription or e.g. alterations in protein translation or degradation. Second, while Topaz Q69M protein levels following SNI did appear to be elevated, the results were very variable, which means that we cannot rule out that the effects we observed are specific to the AAV9.CAG.GCaMP6s.WPRE.SV4 vector. We also have not yet explored differences in GCaMP protein expression across time. Finally, intracellular pH was not directly measured, and therefore it is possible that some of the fluorescent changes are mediated by increases in pH, in addition to increased transgene expression.

## Conclusion

We conclude that GCaMP6s baseline fluorescence in mice is increased in different models of nerve injury following AAV9-mediated delivery. This effect appears to be specific to direct damage via transection or ligation, as it cannot be observed in spared nerves within SNI DRG or in nerves that are intact but exposed to highly inflammatory environments^32^. Our data suggest that the increase in fluorescence is mostly due to an injury-induced elevation in GCaMP6s protein. However, other injury-induced cellular processes may be involved. We therefore recommend that researchers performing in vivo calcium imaging experiments to study direct nerve injury consider the use of transgenic GCaMP mouse lines. Injury-induced increases in GCaMP6s protein levels may disrupt important cellular processes, such as calcium signalling, and could interfere with the mechanisms under investigation.

## Declarations

### Ethics approval

All experiments were performed in accordance with the United Kingdom Home Office Animals (Scientific Procedures) Act (1986). All animal experiments in Canada were conducted in accordance with the guidelines of the Canadian Council on Animal Care and were approved by the Laval University Animal Protection Committee. All animal procedures were approved by the Johns Hopkins University Animal Care and Use Committee and complied with NIH guidelines.

### Availability of data and materials

Data used to generate each figure will be shared on the Zenodo. Analysis scripts used to process and analyse *in vivo* imaging data will be made available on Github.

### Authors’ contributions

Authors’ contributions: Author contributions: G.G. conceived, designed, and performed experiments, analysed data, and wrote the manuscript. F.D. provided conceptual input to the manuscript and edited the manuscript. A.C.M provided conceptual input, performed experiments, analysed data and wrote the manuscript. Y.W & Q.Z. analysed data and reviewed manuscript. F.W analysed data and reviewed manuscript. Y.D.K. provided conceptual input and reviewed manuscript. M.P. reviewed manuscript.

## Acknowledgements

We thank Dr Marie-Eve Paquet and the rest of the viral vector core at the Canadian Optogenetics and Vectorology Foundry (RRID SCR_016477) for making custom-designed viral vectors for experiments.

## Authors’ information

This research was funded in whole, or in part, by UKRI and the Wellcome Trust. For the purpose of open access, the authors have applied a CC BY public copyright licence to any Author Accepted Manuscript version arising from this submission.

