## Supplementary materials for "Nerve Injury Increases AAV9-Delivered GCaMP6s Protein Levels in Sensory Neurons"

**Supplementary Movies**

**Supplementary movie 1. L4 DRG neuronal GCaMP6s signals at baseline at 3-weeks following spared nerve injury** Movie shows a GCaMP6s confocal imaging timelapse recorded at 3.65Hz.

**Supplementary movie 2. L4 DRG neuronal GCaMP6s signals in response to electrical stimulation under 488 nm and 405 nm excitation.** Movie shows a GCaMP6s confocal imaging timelapse recorded at 3.65Hz. Electrical stimulation was applied to the nerve during 488 nm excitation and 405 nm excitation. As expected, fluorescence increases whilst stimulating at 488 nm and decreases slightly at 405nm.

**Supplementary Figures**

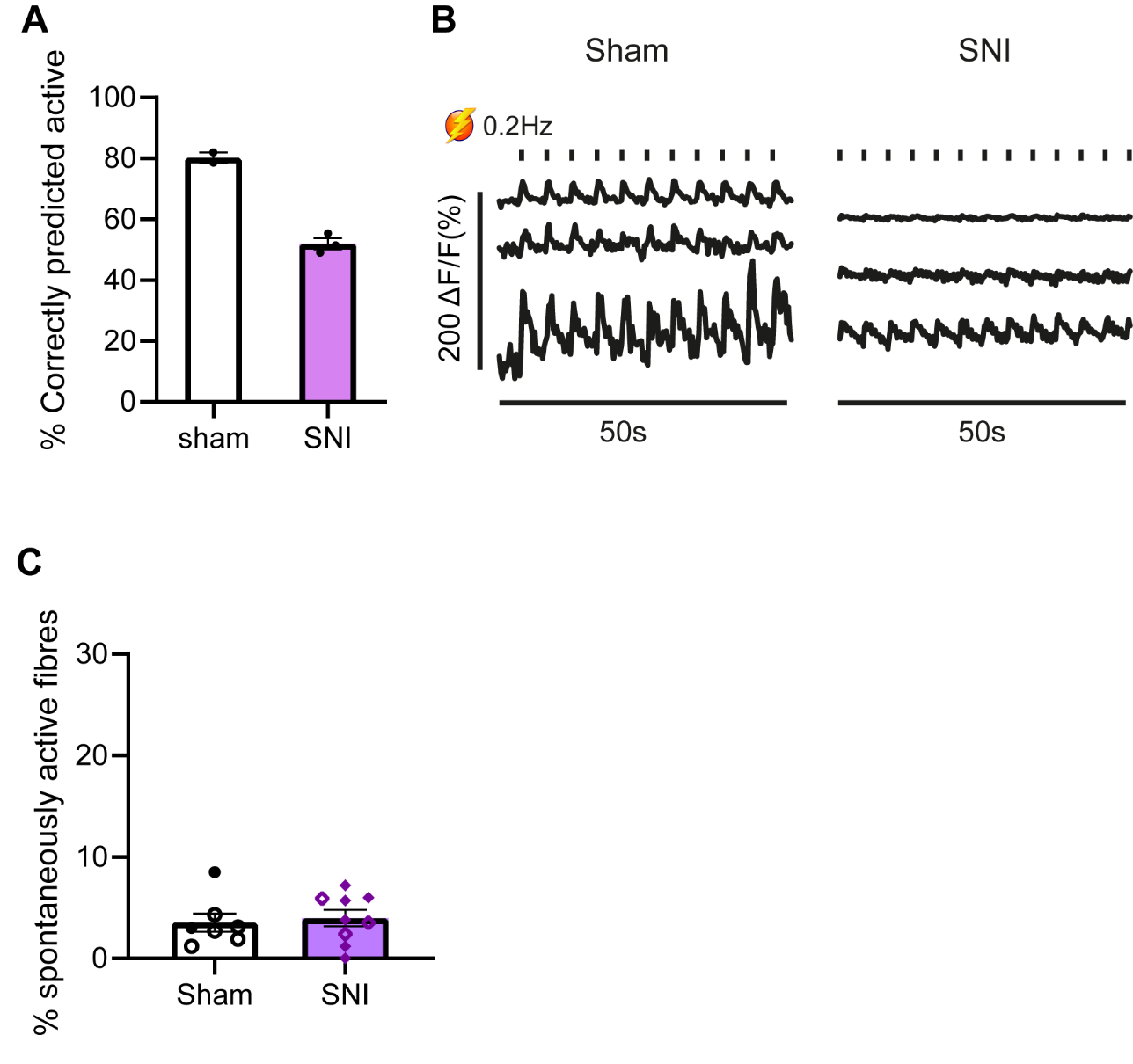
**Supplementary figure 1. Spontaneous activity could not be accurately assessed in injured sensory neurons** A) Graph shows the average number of electrically stimulated neurons predicted active by detection algorithm in sham and SNI mice. B) Representative traces of neurons during electrical stimulation at 0.2Hz. C) Graph shows the average proportion of intact neurons (with receptive fields) with spontaneous activity in sham and SNI mice. Filled symbols = males; open symbols = females. n = 8-10/group

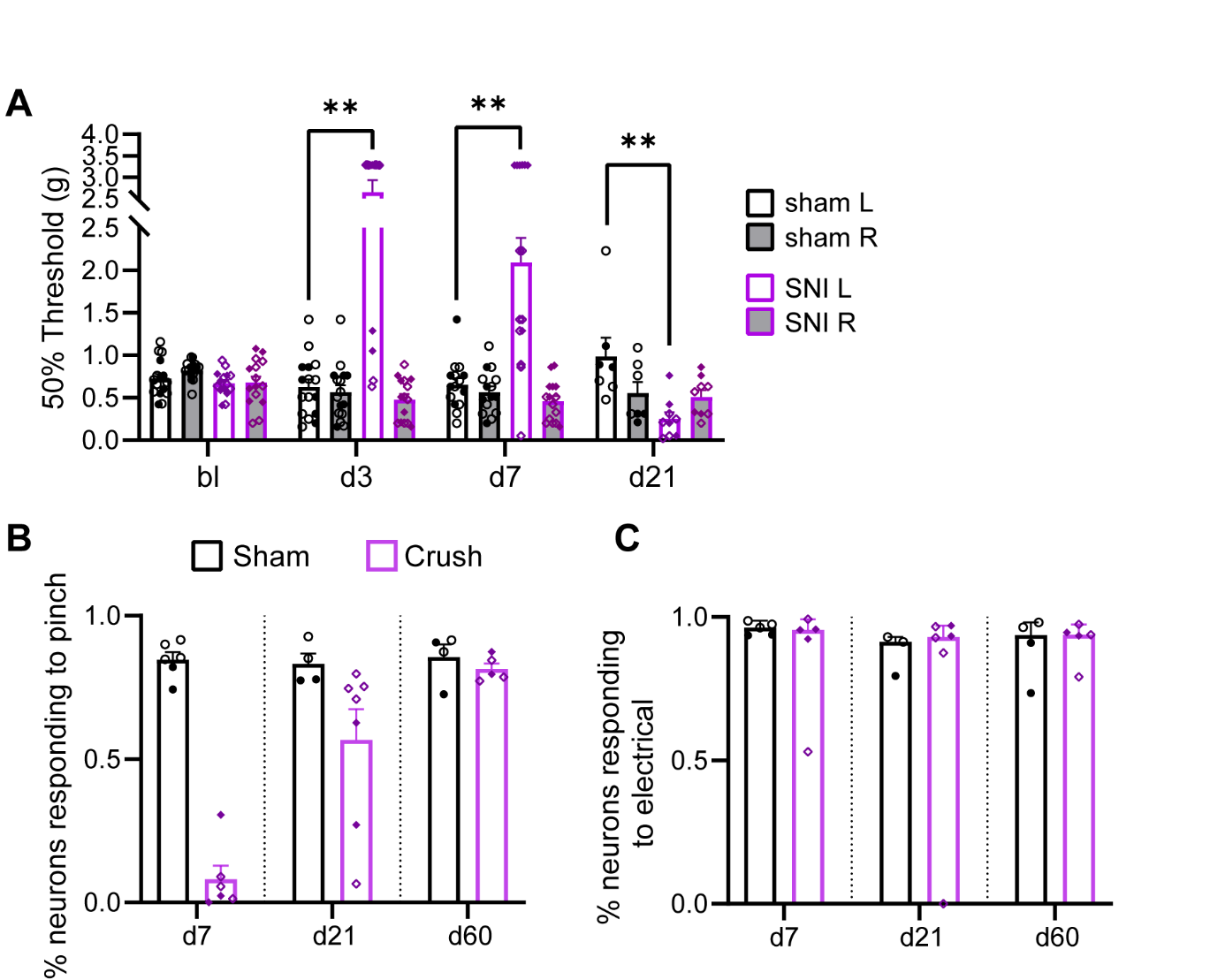

**Supplementary figure 2. Nerve crush mice are less sensitive to mechanical stimulation of the hind paw following injury.** A) The 50% withdrawal threshold calculated following Von Frey hair stimulation of the hind paw in sham and crush mice. B&C) Graphs show the proportion of neurons responding to hind paw pinch (B) and electrical stimulation of the nerve between the crush site and the DRG (C). For all graphs, each point represents data from one animal. Graphs show mean + SEM. Filled symbols = males; open symbols = females. n = 8-10/group ** p<0.01, Bonferroni corrected post hoc comparisons following a linear mixed-effects model.

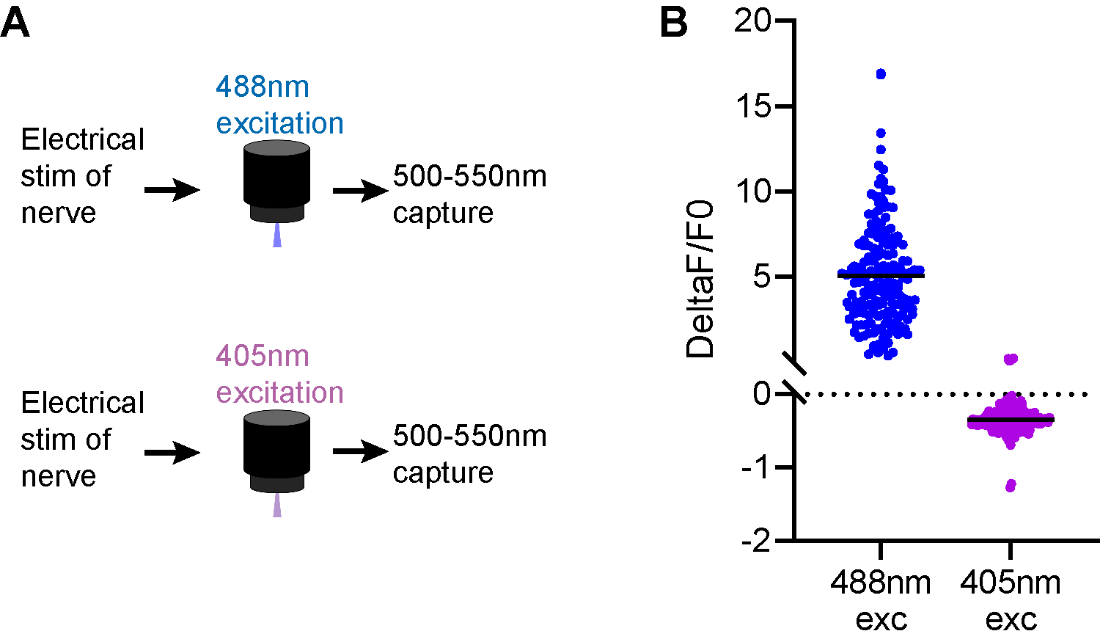

**Supplementary figure 3. Neuronal GCaMP6s responses following electrical excitation under 488 nm and 405 nm excitation.** A) Schematic of experimental paradigm. B) Quantification of neuronal GCaMP6s responses to electrical stimulation under 488 nm and 405 nm light. n=179 neurons from n=1 SNI mouse. Graph shows mean + SEM. Quantification from the recording shown in supplementary movie 1.

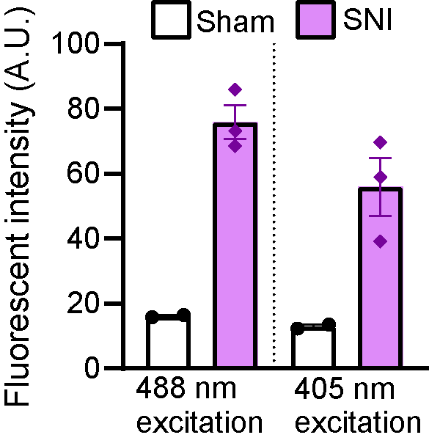

**Supplementary figure 4. Increased fluorescence following nerve injury in GCaMP6s neurons excited by 405 and 488nm light.** Average neuronal fluorescence measured in SNI mice when excited at 488 nm and 405 nm. Microscope settings were identical to those used in Figure 3B, except that a longer pixel dwell time was unintentionally used in these experiments. Graph shows mean + SEM. Filled symbols = males. n = 2-3/group

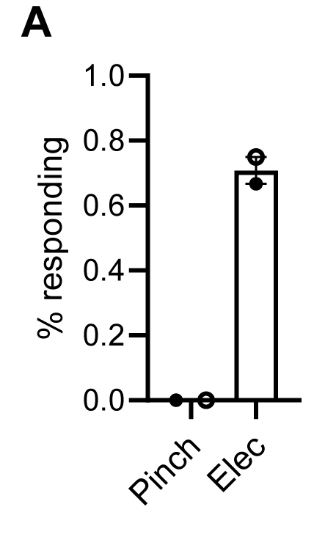

**Supplementary figure 5. The majority of Twitch-2B neurons respond to electrical stimulation of the nerve in crush mice** A) Graph shows the proportion of neurons responding to hind paw pinch and to electrical stimulation of the sciatic nerve in Twitch-2B mice following nerve crush. Electrical stimulation was applied between the injury site and the DRG. Graph shows mean + SEM. Filled symbols = males; open symbols = females. N=2 mice.

**Supplementary tables**

| **Virus** | **Manufacture** | **Titres (vg/ml)** | **Route of administration** | **Age** |
| --- | --- | --- | --- | --- |
| AAV2/9.CAG.GCaMP6s.WPRE.SV4  #100844 | Addgene, Watertown, MA, USA | 1×10¹³ vg/mL | Subcutaneous | Postnatal |
| AAV9.CAG.Flex.GCaMP6s #100842 | Addgene, Watertown, MA, USA | 1×10¹³ vg/mL | Intraplantar | Postnatal |
| AAV2/php.eB-CAG-Twitch 2b (Lot 1189) | Viral Vector core, COVF, Québec, Canada | 2×10¹³ vg/mL | Intrathecal | Adult |
| AAV2/9-CAG-DIO-Topaz(Q69M)-Cerulean-NRN1 (Lot 2749) | Viral Vector Core, COVF, Québec, Canada | 1×10¹³ vg/mL | Subcutaneous | Postnatal |

**Supplementary table 1. Details of the viruses used to express fluorescent sensors**

| Experiment | Primary outcome measure | Statistical test | # Groups | Animals/ group | Observed effect size | Sensitivity analysis for row sample size/test |
| --- | --- | --- | --- | --- | --- | --- |
| SNI GCaMP imaging | F_0_ | 2-way ANOVA | 2 | 8-10 | f = 1.02 | f = 0.7 |
| SNI GCaMP imaging spared vs injured | F_0_ | 1-way ANOVA | 2 | 7-9 | f = 1.42 | f = 0.70 |
| Crush GCaMP imaging | F_0_ | Linear mixed-effects model | 2 | 4-6 | f = 1.04 | f = 0.51 |
| Cuff GCaMP imaging | F_0_ | Unpaired T-test | 2 | 6-7 | d = 1.76 | d = 1.71 |
| SNI GCaMP lidocaine | F_0_ | Paired T-test within animal | 1 | 6 | d = 0.2 | d = 1.43 |
| Twitch-2B | YFP/CFP | Unpaired T-test | 2 | 3-4 | d = 0.82 | d = 2.68 |
| SNI Topaz Q69M Cerulean | YFP/CFP | Unpaired T-test | 2 | 3 | d = 2.56 | d = 3.07 |
| Crush Topaz Q69M Cerulean | YFP/CFP | Unpaired T-test | 2 | 3 | d = 8.75 | d = 3.07 |
| Crush Western Blot Topaz Q69M Cerulean | Protein level | Unpaired T-test | 2 | 3-4 | d = 1.02 | d = 2.22 |
| SNI Western Blot GCaMP | Protein level | Wilcoxin test within animal | 1 | 6 | d = 0.79 | d = 1.23 |
| SNI Transgenic GCaMP | F_0_ | Unpaired T-test | 2 | 8 | d = 0.36 | d = 1.51 |

**Supplementary Table 2.** Summary of statistical tests and n-numbers used and the effect sizes we observed. The last column provides a sensitivity analysis, indicating the minimum effect sizes that can theoretically be detected with 80% probability when carrying out an experiment with the statistical test and n number provided for each row.

**Western blots**

| 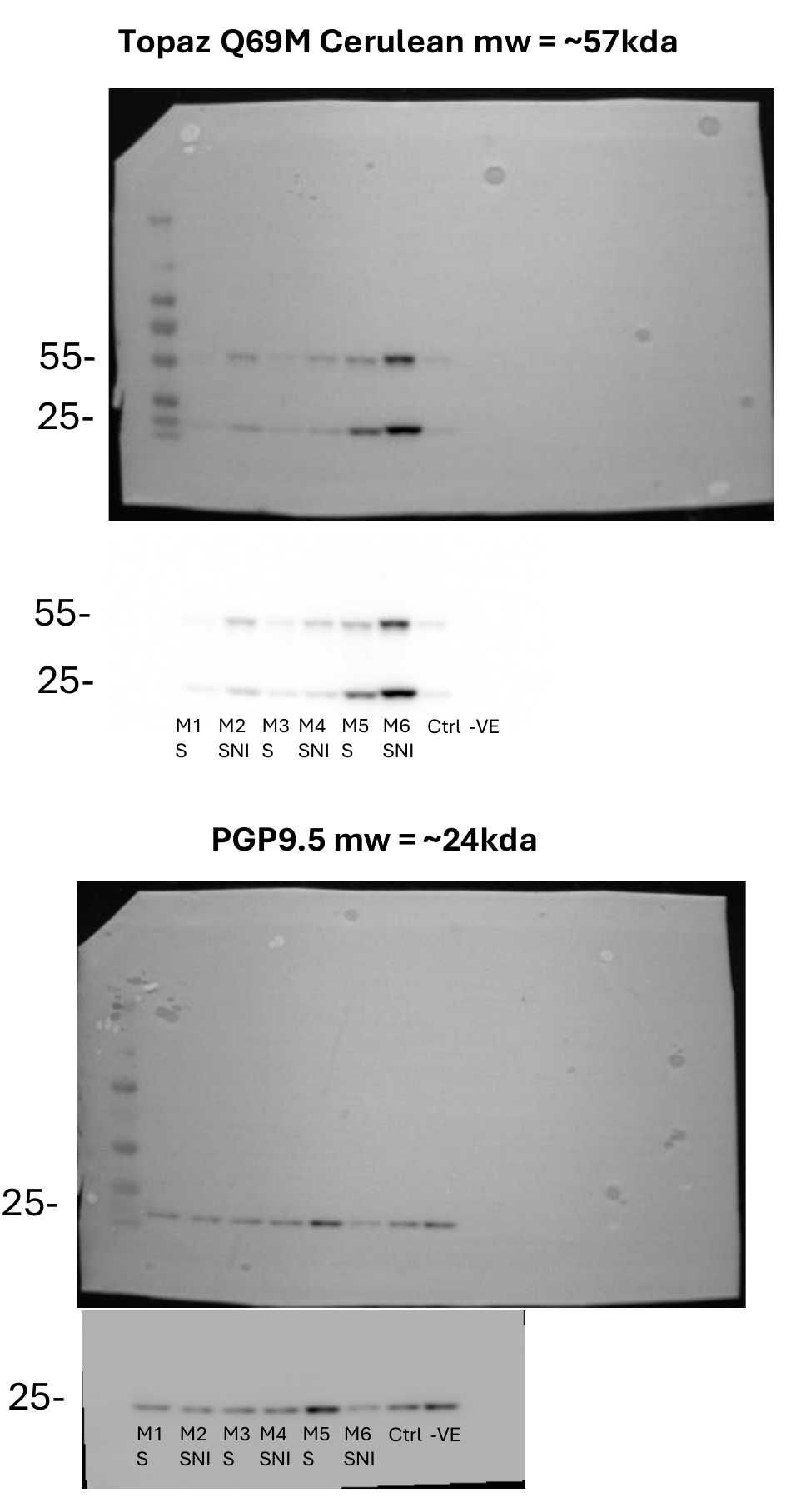 | PageRuler™ Plus Prestained  Protein Ladder, 10 to 250 kDa  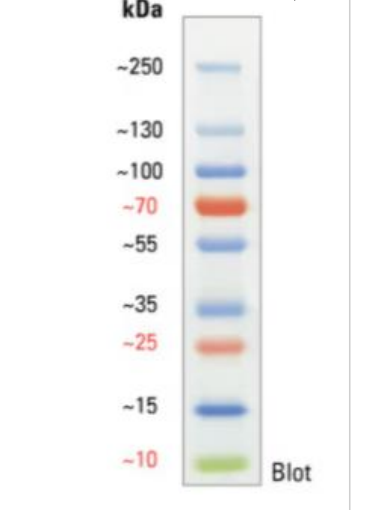  Full blots for Figure 5a)  Imaging order:   1) TopazQ69M Cerulean with anti-GFP 2) PGP9.5 with anti-PGP9.5 (After stripping)   S = L3/L4 DRGs from sham mouse  SNI = L3/L4 DRGs from SNI mouse  Ctrl = L3/L4 DRGs from ctrl mouse no injury  -ve = L3/L4 DRGs from wt mouse (no Topaz 69M Cerulean) |
| --- | --- |

| 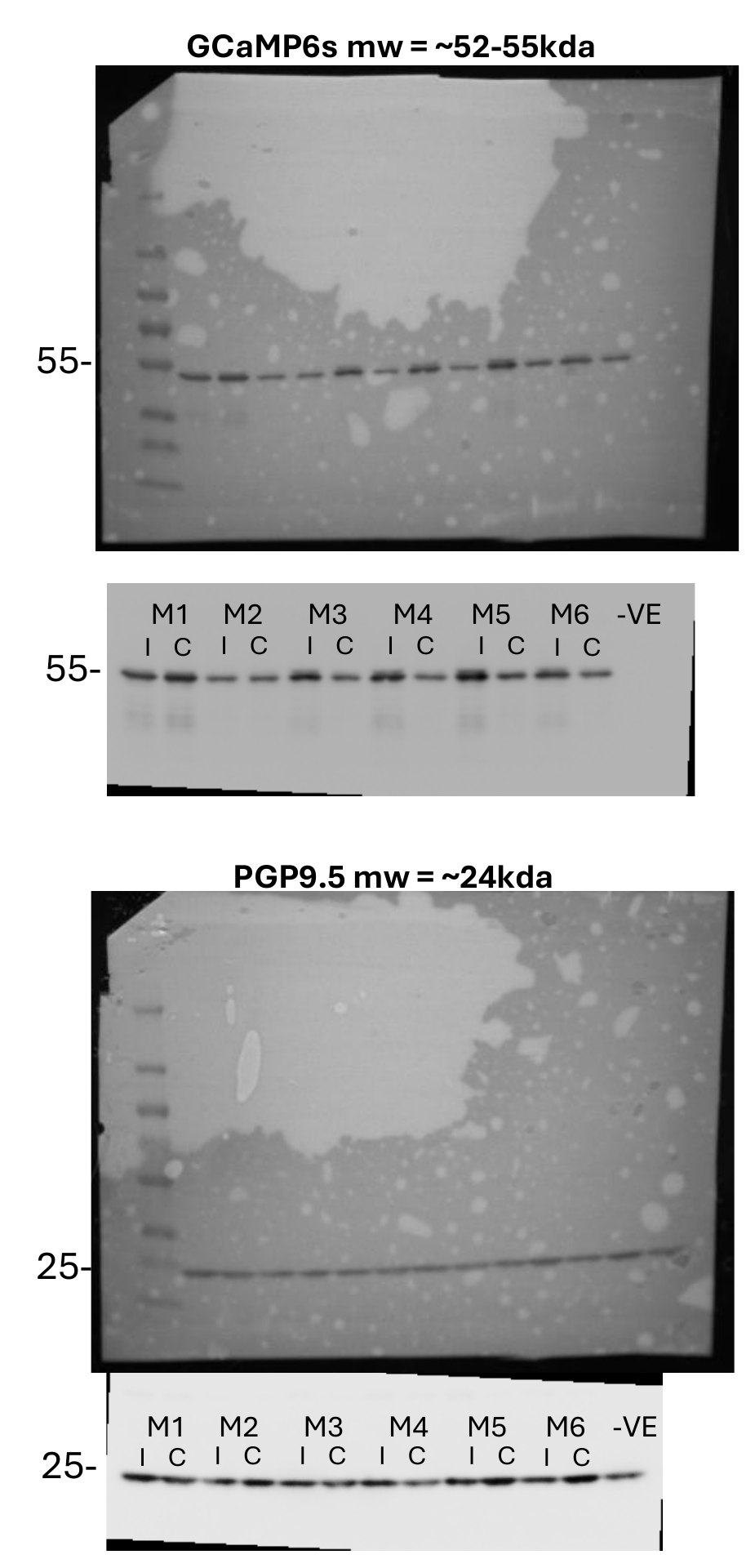 | PageRuler™ Plus Prestained  Protein Ladder, 10 to 250 kDa  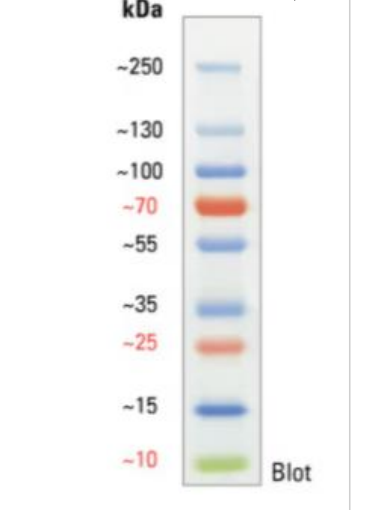  Full blots for Figure 5b)  Imaging order:   1) GCaMP6s with anti-GFP 2) PGP9.5 with anti-PGP9.5 (After stripping)   I = L3/L4 DRGs ipsilateral to crush  C = L3/L4 DRGs contralateral to crush  -ve = L3/L4 DRGs from wt mouse (no GCaMP) |
| --- | --- |
